# INTENTIONAL CONTROL OF APERIODIC CORTICAL DYNAMICS REVEALS A CAUSAL CONTRIBUTION TO METACONTROL

**DOI:** 10.64898/2026.11.30.770360

**Authors:** Yaru Zhang, Meng Zhang, Mengyao Yang, Lorenza Colzato, Bernhard Hommel

**Affiliations:** Shandong Provincial Key Laboratory of Brain Science and Mental Health, Faculty of Psychology, Shandong Normal University, Jinan, China

**Keywords:** neurofeedback, EEG, aperiodic exponent, metacontrol

## Abstract

Adaptive cognition requires a balance between persistent and flexible modes of information processing. Growing evidence links the aperiodic exponent (AE) of the electroencephalographic power spectrum to such metacontrol states, but existing findings are largely correlational and therefore do not establish causal involvement. Here, we tested whether intentional control of aperiodic cortical dynamics alters metacontrol-related processing. Participants underwent neurofeedback training designed to modify AE in opposite directions and subsequently completed tasks assessing conflict processing and response inhibition. We examined whether participants could learn to regulate AE, whether training effects generalized beyond the neurofeedback context, and whether induced changes were accompanied by corresponding changes in neural and behavioral measures of metacontrol.

Participants successfully learned to modulate AE during neurofeedback. Although training did not produce enduring changes in resting-state AE, effects transferred to task-related cortical activity and persisted beyond the immediate training context. Critically, neurofeedback-induced changes in AE were accompanied by changes in electrophysiological and behavioral indicators of metacontrol that were consistent with shifts in processing style. These findings move beyond correlational associations by demonstrating that intentional modulation of aperiodic cortical dynamics influences metacontrol-related processing. While the results do not establish that aperiodic activity itself constitutes the mechanism of metacontrol, they indicate that aperiodic cortical dynamics are causally implicated in the regulation of cognitive state. More broadly, the findings support the view that large-scale cortical dynamics contribute actively to the organization of human cognition.

## INTRODUCTION

Adaptive cognition depends on the brain’s ability to balance competing computational demands. Effective goal pursuit requires stable representations that protect ongoing processing from distraction and interference, yet successful adaptation also depends on the capacity to integrate novel information and modify behavior in response to changing circumstances. The challenge of simultaneously supporting stability and flexibility is pervasive across cognitive domains and has been proposed to constitute a fundamental organizational principle of human cognition.

The Metacontrol State Model (MSM; Hommel, 2015; Hommel & Colzato, 2017) conceptualizes this challenge as a dynamic regulation of processing states along a persistence-flexibility dimension (Egner, 2023; Hommel et al., 2024). Persistent states prioritize focused processing, strong top-down guidance, and efficient shielding of current goals and actions, whereas flexible states favor broad information integration, exploration, and responsiveness to contextual information. Numerous situational, pharmacological, developmental, and individual-difference factors have been shown to influence performance in ways consistent with this framework (Eppinger et al., 2021; Hommel & Colzato, 2017; Kang & Yu-Chin, 2024), suggesting that metacontrol reflects a domain-general mode of cognitive organization rather than a task-specific control process.

While increasing evidence supports the existence of relatively stable and dynamically adjustable metacontrol states, the neural mechanisms responsible for establishing and maintaining such states remain poorly understood. More generally, cognitive neuroscience still lacks a clear account of how large-scale cortical dynamics shape global modes of information processing (Bressler & Menon, 2010). Identifying neural variables that operate at this systems level is therefore essential for understanding how brains transition between qualitatively different cognitive states (Bressler & Menon, 2010).

One promising candidate is the aperiodic component of cortical activity (Donoghue et al., 2020). Traditionally treated as background noise, aperiodic activity is now increasingly recognized as a potentially meaningful property of neural population dynamics (Preston et al., 2026). The aperiodic exponent (AE), which characterizes the slope of the neural power spectrum, has been associated with a broad range of phenomena, including cognitive performance, aging, arousal, cortical excitability, and large-scale shifts in processing state (Hemmerich et al., 2026). Unlike oscillatory activity, which is commonly linked to specific computations or functional networks, aperiodic activity may capture more global properties of cortical organization that influence information processing across multiple systems and timescales (Preston et al., 2026).

Particularly intriguing is the accumulating evidence linking AE to metacontrol. Across several studies, higher AE values have been associated with more persistent modes of processing (Pi et al., 2024; Zhang et al., 2023), whereas lower AE values have been associated with increased flexibility (Fan et al., 2026; Zhang et al., 2026). Such findings suggest that aperiodic activity reflects a neural dimension systematically related to the regulation of cognitive state. However, the interpretation of these associations remains uncertain. Existing evidence is overwhelmingly correlational and therefore cannot determine whether aperiodic activity merely accompanies changes in metacontrol, whether it contributes directly to their implementation, or whether both arise from a common underlying process. Consequently, the functional significance of aperiodic activity for cognitive state regulation remains unresolved.

This limitation reflects a broader challenge in contemporary research on large-scale brain dynamics (Bressler & Menon, 2010). Measures that covary with cognition are often interpreted as markers of neural mechanisms, yet observational evidence alone cannot establish causal relevance. Demonstrating causal involvement requires intervening on the neural variable itself and determining whether such intervention modifies subsequent cognitive processing. From this perspective, experimental manipulation of aperiodic activity provides a critical test of its functional significance.

Neurofeedback offers a unique opportunity to conduct such a test. By providing participants with real-time information regarding ongoing neural activity, neurofeedback can be used to train voluntary modulation of specific neural signals and to examine downstream consequences of that modulation (Sitaram et al., 2017). If changes in aperiodic cortical dynamics are followed by corresponding changes in metacontrol-related neural and behavioral measures, aperiodic activity cannot be regarded as a purely epiphenomenal correlate of cognitive state. Instead, it would need to be considered causally implicated in the processes through which cognitive states are established, maintained, or expressed.

Importantly, the present study does not assume that the aperiodic exponent itself constitutes the neural mechanism of metacontrol. AE is instead treated as an experimentally accessible dimension of cortical dynamics that reliably covaries with metacontrol-related phenomena—a useful and theoretically meaningful proxy, that is. Demonstrating that manipulation of this dimension alters cognitive processing would establish causal relevance irrespective of whether AE reflects the mechanism itself, one component of that mechanism, or a macroscopic signature of underlying network processes. The critical question is therefore not what AE ultimately represents, but whether altering it changes the operation of the cognitive system.

The present study addressed this question using neurofeedback designed to modify AE in opposite directions. Participants wore EEG caps, so that AE could be continuously monitored, and they were able to control the position of a rocket on a screen in front of them by changing their AE. One group of participants were to move the rocket down by reducing their AE (the Flexibility group), while another group was instructed to move the rocket up by increasing it (the Persistence group). We first investigated whether participants could voluntarily regulate the rocket (i.e., the AE) at all. We then examined whether acquired regulation generalized beyond the immediate training context by comparing resting state AEs before the training and at several timepoints after the training, up to one month later. Finally, and most importantly, we tested whether experimentally induced alterations in AE were accompanied by corresponding changes in neural and behavioral indicators of metacontrol in two behavioral tasks (a flanker task and a Go/Nogo task), and whether these changes were stable across timepoints. Learning to upregulate AE was expected to elevate AEs in the more persistence-heavy conditions of the two tasks (in incongruent trials of the flanker task and the less frequent Nogo trials of the Go/Nogo task) and to reduce the performance costs in these conditions, whereas learning to downregulate AE could have the opposite effect. Together, these analyses provide an experimental assessment of whether modification of aperiodic cortical dynamics influences cognitive state regulation, thereby clarifying the causal contribution of large-scale cortical dynamics to human cognition.

## METHODS

### Participants

The present study was part of the larger NoMET project that addresses several scientific objectives regarding metacontrol and is documented on the Open Science Framework (OSF; see https://osf.io/58ncv/ for the complete list of variables and of the analyses reported here). A total of 45 right-handed young adults aged 18–25 years were initially enrolled in the study from the local university community. Four participants discontinued the study during the neurofeedback training phase because of a family emergency (n = 1) or scheduling conflicts (n = 3), and one additional participant was excluded because overall accuracy on the pre-training flanker task was below 75%. The final analytic sample comprised 40 participants (20 females; *M*_age_ = 20.90 years, *SD* = 1.78), who were assigned to either a Persistence training group (*n* = 20; 10 females; *M*_age_ = 20.80 years, *SD* = 1.54) or a Flexibility training group (*n* = 20; 10 females; *M*_age_ = 21.00 years, *SD* = 2.03). The sample size was comparable to previous EEG neurofeedback studies (Enriquez-Geppert et al., 2014; Li et al., 2026). The groups did not differ in age, *t*(38) = 0.35, *p* = .727. All participants were undergraduate or graduate students, had normal or corrected-to-normal vision, reported no history of neurological or psychiatric disorders, and had no previous experience with neurofeedback training. Participants provided written informed consent in accordance with the Declaration of Helsinki and received monetary compensation of 660 CNY. The study protocol was approved by the Ethics Committee of Shandong Normal University (SDNU 2025006).

### Procedure

To minimize potential circadian influences, all experimental sessions were conducted between 08:00 and 18:00 local time in a quiet laboratory environment and, where possible, scheduled at a similar time of day for each participant. The study comprised one pre-training assessment, eight neurofeedback training sessions completed over 10 consecutive days, and three post-training assessments (Fig. 1).

**Fig. 1.**
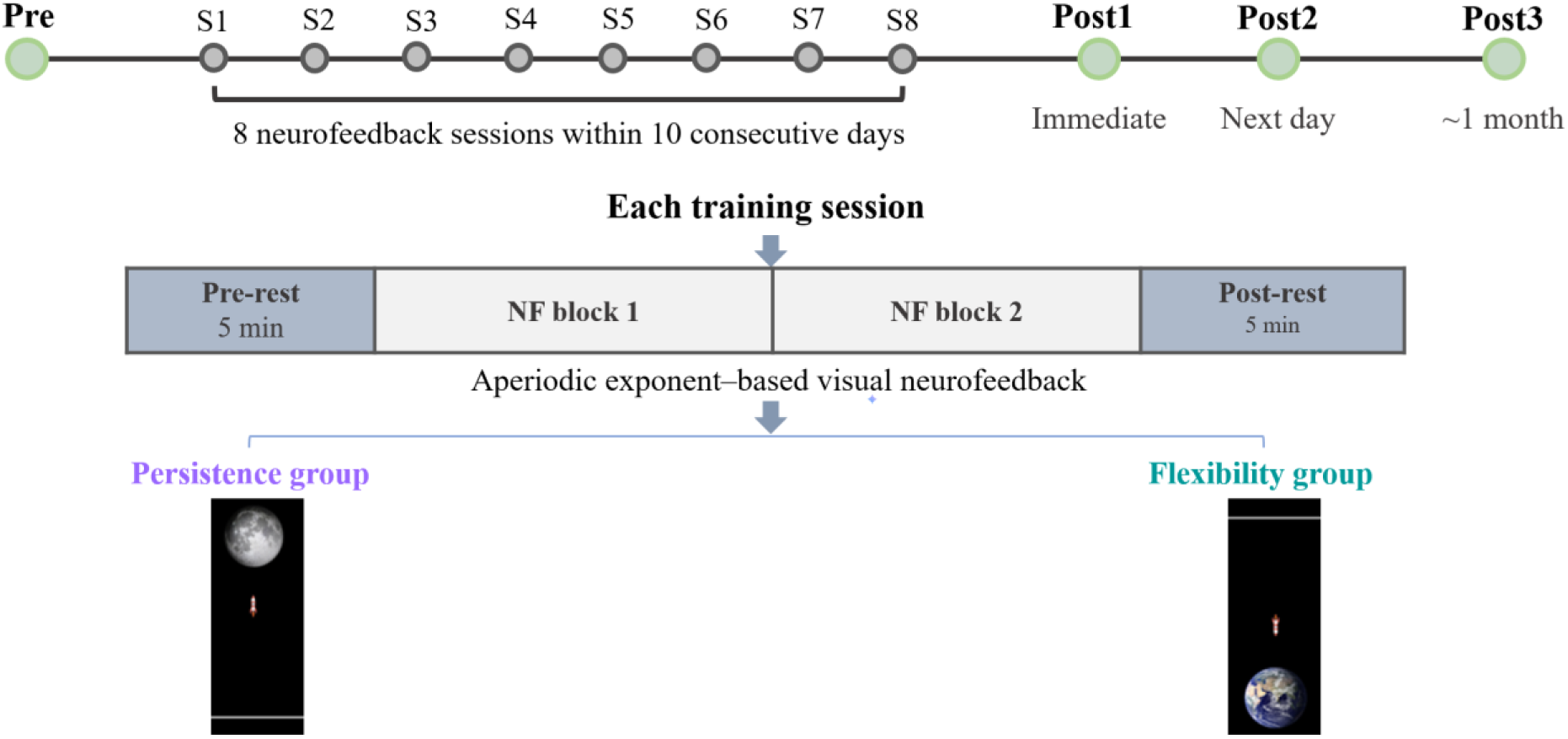
Experimental design and neurofeedback procedure. Resting-state EEG and performance on the flanker and Go/NoGo tasks were assessed before training (Pre), immediately after training (Post1), the following day (Post2), and 32–36 days later (Post3). Eight neurofeedback sessions (S1–S8) were completed within 10 consecutive days, each comprising two feedback blocks (≤ 12 min each) flanked by 5-min resting-state recordings. The Persistence and Flexibility groups (*n* = 20 each) were instructed to increase or decrease the aperiodic exponent, respectively, moving the rocket toward the Moon or Earth. The timeline is not drawn to scale.

The pre-training assessment included questionnaires, a 5-min eyes-open resting-state EEG recording, and the flanker and Go/NoGo tasks. Neurofeedback training began the following day. Each training session comprised a 5-min pre-task resting-state recording, two neurofeedback blocks separated by a 2–3-min break, and a 5-min post-task resting-state recording. Participants received either the Persistence protocol, reinforcing increases in the aperiodic exponent, or the Flexibility protocol, reinforcing decreases. They were informed only of their assigned regulation goal and were unaware of the opposite protocol.

Assessments were repeated immediately after the final training session (Post1), on the following day (Post2), and 32–36 days after training (Post3). The present article reports neurofeedback performance, resting-state and task-related aperiodic EEG activity, and behavioral performance.

### Resting-State Recording

Resting-state EEG was recorded for 5 min under eyes-open conditions. Participants were instructed to maintain fixation on a white cross displayed centrally against a dark gray background, remain awake and relaxed, breathe and blink naturally, and avoid unnecessary head, body, and muscle movements to minimize EEG artifacts.

### Cognitive Tasks

Stimuli were presented and behavioral responses were recorded using Presentation software (Neurobehavioral Systems, Inc., Berkeley, CA, USA; https://www.neurobs.com/).

Two cognitive tasks were administered to assess complementary aspects of cognitive control: a Go/NoGo task assessing response inhibition and a flanker task assessing conflict control. Across participants, the order of the two tasks was counterbalanced at each assessment time point. Participants were given a rest break of approximately 3 min between tasks, with additional time provided if needed.

### Flanker task

An arrow flanker task (Konjusha et al., 2022; Kopp et al., 1996) was used to assess conflict inhibition (Fig. 2). Participants responded to the direction of a central target arrow while ignoring two vertically aligned flankers. The flankers appeared for 200 ms before the target, after which the flanker–target array remained on screen for 300 ms. Responses were recorded from target onset for up to 200 ms after stimulus offset, followed by a variable intertrial interval (ITI) of 700–1100 ms. Participants pressed “F” for left-pointing and “J” for right-pointing targets. Trials were congruent when flankers and target pointed in the same direction and incongruent when they pointed in opposite directions. The task comprised 480 trials (320 congruent, 160 incongruent) presented in randomized order across four blocks. At pre-training, participants completed a 20-trial practice block with trial-by-trial feedback; no additional practice was provided at post-training assessments. Reaction time (RT) of correct trials and percentage of errors (PE) were measured and analyzed.

**Fig. 2.**
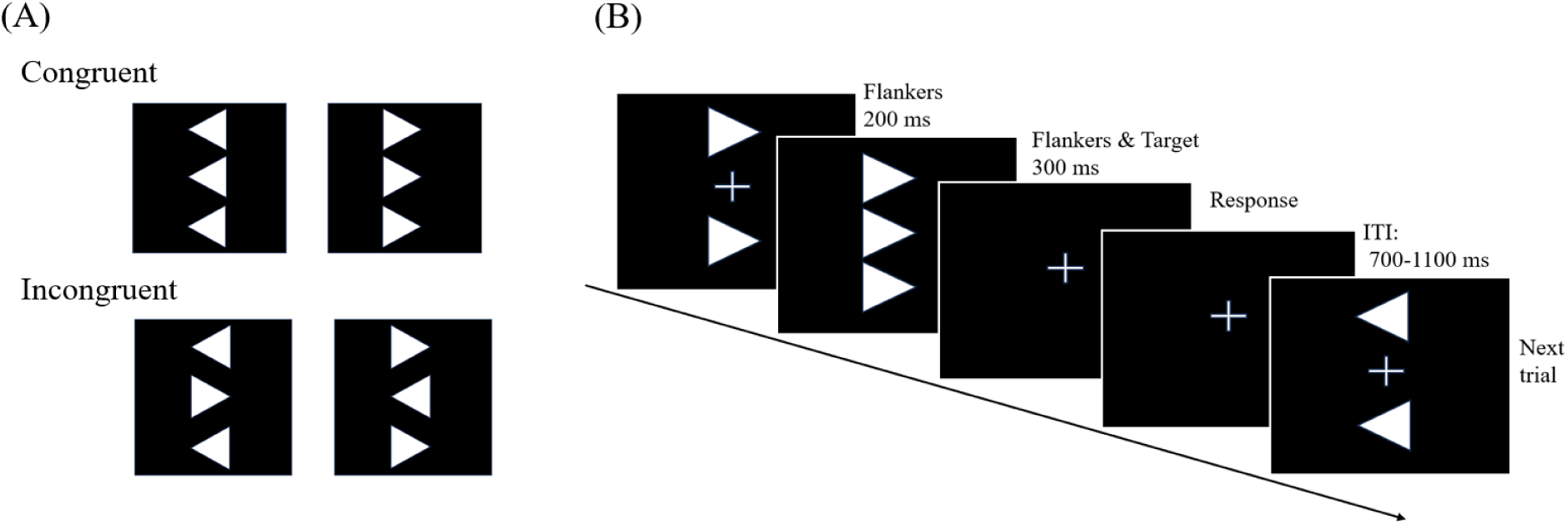
Schematic of the flanker task. **(A)** Congruent and incongruent trial types. **(B)** Trial sequence, including the 200-ms flanker-only period, 300-ms flanker–target presentation, response period, and variable ITI (700– 1100 ms).

### Go/NoGo task

As illustrated in Fig. 3, participants pressed the space bar with their right hand as quickly and accurately as possible following a green circle (Go) and withheld their response following a red cross (NoGo). Stimuli were presented for 200 ms, followed by a fixation cross for up to 2000 ms. Responses were recorded for up to 2200 ms from stimulus onset, followed by a variable intertrial interval (ITI) of 700–1100 ms. Go trials were classified as correct responses or misses, and NoGo trials as correct rejections or false alarms. The task comprised 400 trials (70% Go, 30% NoGo) presented in four randomized blocks of 100 trials. Reaction time (RT) of correct trials and percentage of errors (PE) were measured and analyzed.

**Fig. 3.**
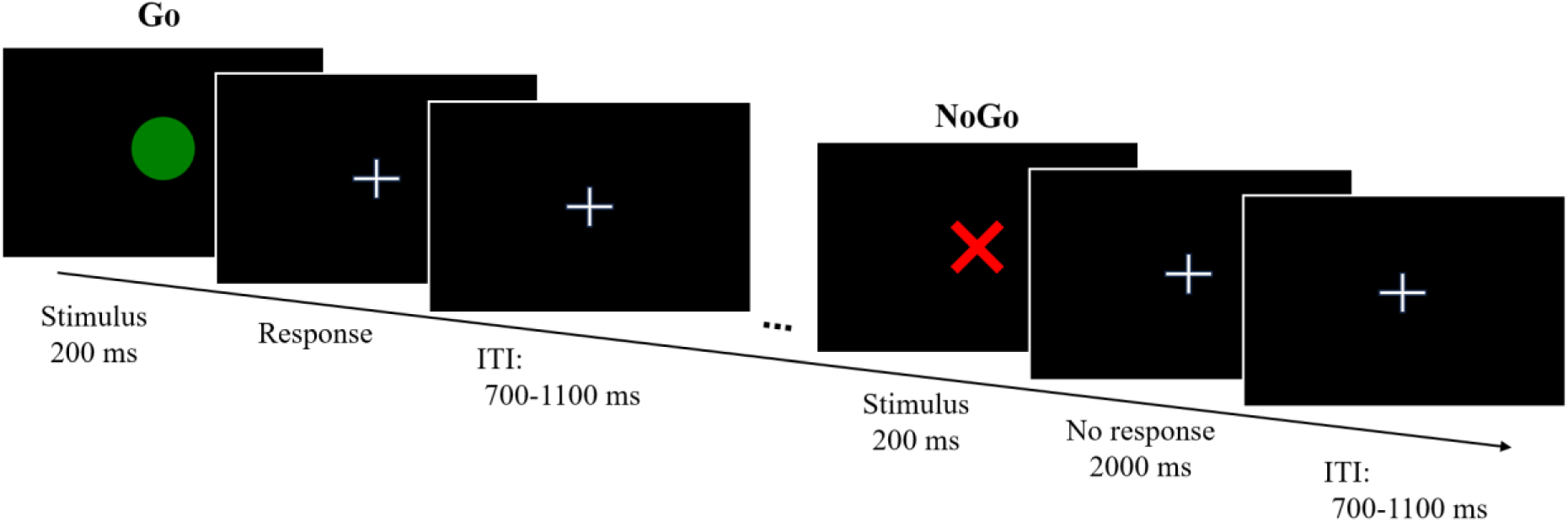
Schematic of the Go/NoGo task. Each stimulus was presented for 200 ms, followed by fixation and a response window of up to 2200 ms. The ITI varied between 700 and 1100 ms. The task comprised 70% Go and 30% NoGo trials.

### Neurofeedback Task

The neurofeedback task was presented using Psychtoolbox-3 (Brainard, 1997; Kleiner et al., 2007; Pelli, 1997). Participants used mental strategies to control a rocket, guiding it toward the Moon in the Persistence condition or back to Earth in the Flexibility condition. No explicit strategies were provided; participants explored how their mental activity influenced the rocket’s movement. Each session comprised two blocks separated by a 2–3-min break. Each block ended upon successful target arrival or after 12 min. Participants were told that performance was assessed by flight altitude and success rate and were instructed to avoid frequent blinking, yawning, and teeth clenching as control strategies. Training was paused if fatigue or discomfort occurred. Strategies were recorded after each session, without additional performance feedback from the experimenter.

### EEG Recording

EEG was recorded using a BrainAmp DC amplifier (Brain Products GmbH, Gilching, Germany). During the four assessments, recordings were obtained using a 64-electrode Ag/AgCl cap arranged according to the extended international 10–20 system. FCz served as the online reference and AFz as the ground. Electrode impedances were maintained below 10 kΩ. Continuous EEG signals were recorded at a sampling rate of 500 Hz, with a digital resolution of 0.5 μV, an input range of ±16.384 mV, and an online recording bandwidth of 0.016–1000 Hz. During neurofeedback sessions, recordings were restricted to FC1, FC2, Fz, Cz, FCz, FP1, TP9, and TP10.

### EEG Processing and Neurofeedback Implementation Assessment EEG Preprocessing

EEG data collected at the four assessment time points were preprocessed using EEGLAB (Delorme & Makeig, 2004) in MATLAB R2020b. Continuous data were downsampled to 256 Hz and filtered using a zero-phase finite impulse response band-pass filter at 0.5 to 45 Hz and a 49–51 Hz notch filter. Segments containing prominent nonphysiological noise were removed by visual inspection. Noisy channels were identified using normalized kurtosis (z-score threshold = 5), supplemented by visual inspection, and interpolated using spherical splines (*M* = 0.27 channels per recording, *SD* = 0.79, range = 0–6). Data were average-referenced and decomposed using Infomax ICA. Ocular components were identified using ICLabel classifications and visual inspection and removed (*M* = 2.87 components per recording, *SD* = 1.32, range = 0–17).

Cognitive-task data were segmented into stimulus-locked epochs from −1500 to 1500 ms. Resting-state data were segmented into 3-s windows sliding in 1.5-s steps, yielding 50% overlap; windows spanning discontinuities caused by manual segment removal were excluded. Task epochs and resting-state windows containing amplitudes outside ±100 μV at any analyzed scalp electrode were rejected.

### Training-Session Resting-State Processing

EEG processing for training-session resting-state recordings and online neurofeedback was implemented in MATLAB using FieldTrip (Oostenveld et al., 2011). Training-session EEG was processed at 500 Hz. The pre-task resting-state recording was band-pass filtered at 0.1–45 Hz, notch filtered at 50 Hz, and rereferenced to the average of TP9 and TP10. The mastoid channels were then removed, and FCz was included in the frontocentral training cluster comprising FC1, FC2, Fz, Cz, and FCz. Ocular activity was corrected using linear regression with FP1 as the predictor channel (Schlögl et al., 2007). The resulting regression coefficients were retained for online correction. Corrected data were analyzed in 3-s windows sliding in 1.5-s steps. Channels with peak-to-peak amplitudes exceeding 150 μV were excluded from the corresponding window.

Aperiodic exponents were estimated for each valid training channel using the spectral procedures described under EEG Measures. The mean and standard deviation across valid channel-by-window estimates defined *M*_baseline_ and *SD*_baseline_, respectively, for feedback standardization within each session. Post-task resting-state recordings underwent the same processing to obtain measures of training-related resting-state activity but did not contribute to feedback standardization.

### Online Processing and Feedback Implementation

EEG data were streamed from BrainVision Recorder through the Remote Data Access (RDA) interface and processed in 3-s windows advanced in 1.5-s steps, providing a nominal feedback update every 1.5 s. Filtering and rereferencing followed the training-session baseline procedures, and ocular correction used the regression coefficients derived from that baseline. Aperiodic exponents were estimated using the procedures described under EEG Measures and averaged across the five frontocentral electrodes.

For each window, the frontocentral exponent was standardized as *z*(t) = [*AE*(t) − *M*_baseline_] / *SD*_baseline_. The standardized exponent was transformed using a scaled logistic function, s(z) = 2[2/(1 + exp(−z/3)) − 1], with an output range of (−2, 2), and mapped onto the rocket’s target vertical position. Rocket movement was smoothed using an interpolation factor of 0.05 at each display update, with higher and lower exponents producing upward and downward movement, respectively. The rocket initially appeared at a horizontal baseline marker near the bottom of the display in the Persistence protocol and near the top in the Flexibility protocol. Successful regulation required z(t) ≥ 3 or z(t) ≤ −3, respectively, for two consecutive overlapping windows, jointly spanning 4.5 s of EEG data. When the criterion was met, “Succeed!!” was displayed in the Persistence protocol and “Landed!!” in the Flexibility protocol. Otherwise, the block ended after 12 min and “Time Up!” was displayed.

### EEG Measures Spectral Estimation and Parameterization

Power spectral density (PSD) was estimated using Welch’s method (Welch, 1967). For online neurofeedback and training-session resting-state recordings, PSD was computed within each 3-s analysis window at 500 Hz using the default settings of MATLAB’s pwelch function (333-sample Hamming windows, 50% overlap, and a 512-point FFT), yielding a nominal frequency resolution of approximately 1.5 Hz and a frequency-bin spacing of approximately 1 Hz after zero-padding. To maintain comparable spectral resolution across online analyses, assessment data sampled at 256 Hz were analyzed using 170-sample Hamming windows, 50% overlap, and a 256-point FFT. Resting-state PSDs were averaged across retained 3-s windows. Cognitive-task PSDs were computed separately for the pre-stimulus (−1000 to 0 ms) and post-stimulus (0 to 1000 ms) intervals and averaged across retained correct trials within each condition. To reduce the contribution of evoked activity, the PSD of the condition-specific average ERP was subtracted from the mean single-trial post-stimulus PSD (Gyurkovics et al., 2022; Kałamała et al., 2024).

Spectra were parameterized using the Python fooof package (version 1.0.0; Donoghue et al., 2020) over 3–40 Hz, with a fixed aperiodic mode, peak-width limits of 3–8 Hz, a minimum peak height of 0.05, a maximum of eight peaks, and a peak threshold of 2. The aperiodic exponent was extracted from each spectrum. Assessment exponents were averaged across all 62 analyzed EEG channels, whereas training measures were derived from the predefined frontocentral cluster. The quality of offline spectral parameterization was assessed using the *R²* values returned by FOOOF, averaged within each participant and then summarized across participants. Mean *R²* values were 0.946 (*SD* = 0.017) for training-session resting-state recordings and 0.930 (*SD* = 0.043) for assessment recordings, including resting-state, Flanker, and Go/NoGo recordings.

## RESULTS

Statistical analyses were performed using IBM SPSS Statistics, version 26.0 (IBM Corp., Armonk, NY, USA). Statistical significance was evaluated at *α* = .05 using two-tailed tests. Sphericity was evaluated using Mauchly’s test, and Greenhouse–Geisser corrections were applied when this assumption was violated. Effect sizes for analyses of variance (ANOVAs) are reported as partial eta squared (*η*_*p*_^2^), together with 95% confidence intervals for estimated marginal means. Significant effects and interactions were followed by simple-effects analyses and pairwise comparisons, with false discovery rate (FDR) correction applied to the pairwise comparisons. Higher-order interactions decomposed using lower-order ANOVAs, as appropriate. Group/Instruction (Persistence vs. Flexibility) was treated as a between-participants factor, whereas all other factors varied within-participants.

### Can participants control their aperiodic brain activity?

First, we tested whether participants were able to change their AEs at all and whether they were able to do so according to the instruction—i.e., by increasing or decreasing the exponent. We thus calculated FBsuccess by subtracting the mean exponent of the first 20% of online feedback trials from that of the final 20% for each block. These segments were chosen to balance estimate stability with the temporal specificity of the early and late portions of each block. FBsuccess values were averaged across blocks within each session and analyzed using a 2 (Instruction: Persistence vs. Flexibility) × 8 (Session: 1–8) mixed-design ANOVA. As expected, the two groups differed significantly (*F*(1, 38) = 10.11, *p* = .003, *η*^2^*_p_* = .210), indicating that the up-instruction increased (*M* = 0.073, *SE* = 0.023, 95% CI [0.026, 0.121]) and the down-instruction decreased the AE (*M* = −0.032, *SE* = 0.023, 95% CI [−0.080, 0.015]). However, while the difference value was significantly different from 0 with the up-instruction (*t*(19) = 2.88, *p* = .010), this was not the case for the down-instruction (*t*(19) = 1.51, *p* = .147; Fig. 4A). Neither the main effect of session (*F*(5.11, 194.07) = 1.40, *p* = .225, *η*^2^*_p_* = .036) nor the interaction (*F*(5.11, 194.07) = 0.76, *p* = .582, *η*^2^*_p_* = .020) were significant. Thus, participants successfully learned to increase, but not to decrease, their AE according to instructions, demonstrating that aperiodic cortical dynamics can be voluntarily modulated, and this effect was stable and equivalent across sessions.

**Fig. 4.**
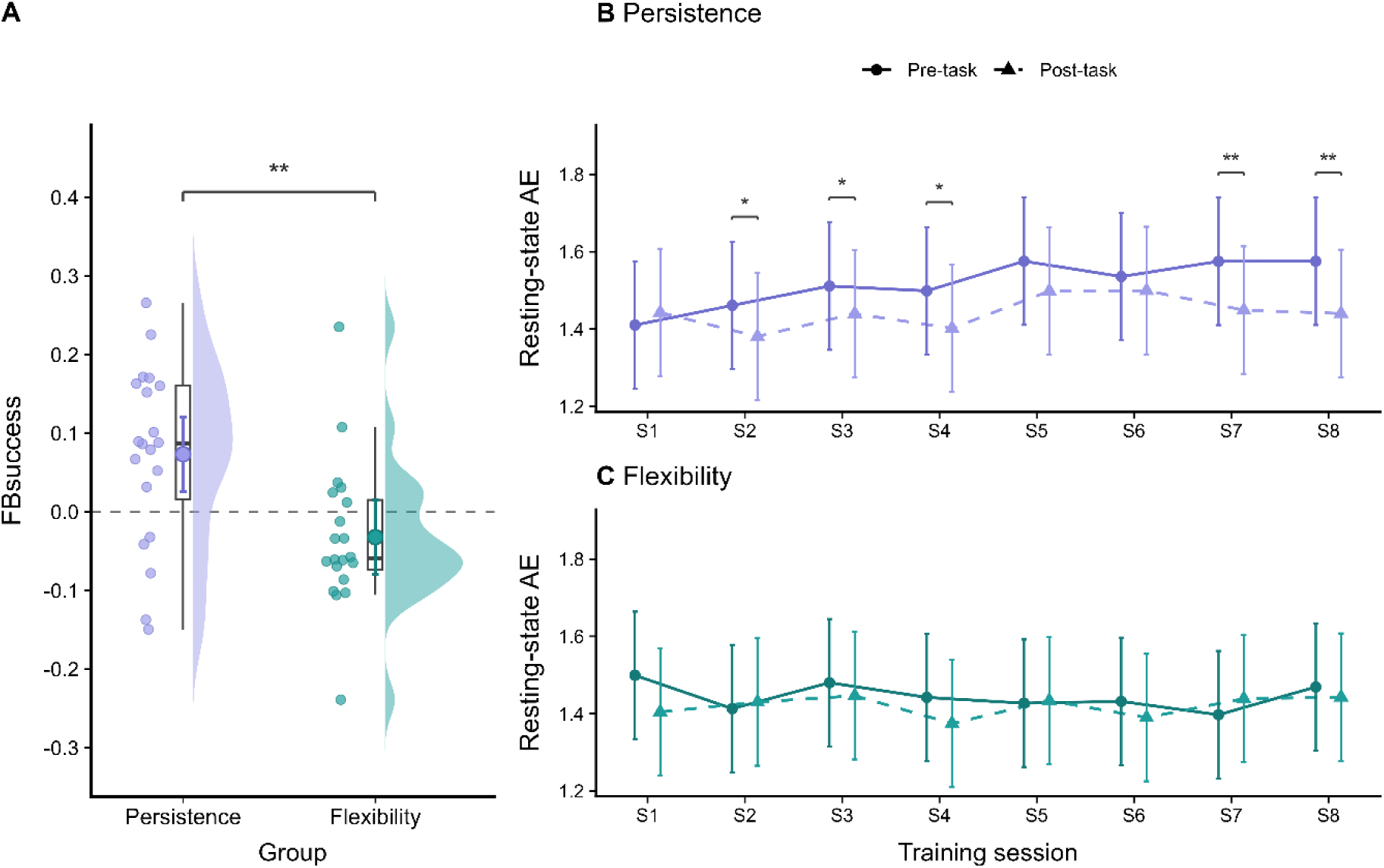
Neurofeedback success and near-transfer effects on resting-state aperiodic activity during training. **(A)** Overall FBsuccess, reflecting the late-minus-early change in the online aperiodic exponent, in the Persistence and Flexibility groups, averaged across blocks and training sessions. Positive and negative values indicate increases and decreases in the exponent, respectively. Dots represent participant-level averages, half-violins show the distributions, and boxplots show the median and interquartile range. Colored circles and error bars indicate estimated marginal means and 95% confidence intervals. The dashed horizontal line denotes no change. **(B–C)** Estimated marginal means and 95% confidence intervals for pre-task and post-task resting-state aperiodic exponents across training sessions in the Persistence **(B)** and Flexibility **(C)** groups. Brackets indicate significant within-session pre–post differences. \**p* < .05, \*\**p* < .01, \*\*\**p* < .001.

### Does control transfer beyond training?

#### Near transfer

Next, we asked whether the observed on-task dynamics would generalize to the off-task resting-state measures of the AE obtained right before and right after the feedback task—in the same session. The corresponding 2 (Group: Persistence vs. Flexibility) × 2 (Timepoint: pre-task vs. post-task) × 8 (Session) ANOVA yielded a significant main effect of Timepoint (*F*(1, 38) = 10.83, *p* = .002, *η*^2^*_p_* = .222), reflecting a lower resting-state AE after task (*M* = 1.432, *SE*= 0.054, 95% CI [1.323, 1.541]) than before task (*M* = 1.481, *SE* = 0.051, 95% CI [1.377, 1.586]). No other main effects or interactions were significant (all *ps* ≥ .111, *η*^2^*_p_* ≤ .066), except for the three-way interaction (*F*(7, 266) = 2.63, *p* = .012, *η*^2^*_p_* = .065). Comparisons between the pre-task and post-task measures showed that, in the up group, post-task AE was significantly lower than pre-task AE in Sessions 2 (*p* = .029), 3 (*p* = .027), 4 (*p* = .021), 7 (*p* = .003), and 8 (*p* = .005; *η*^2^*_p_*= .119–.212), but not in Sessions 1, 5, or 6 (all *ps* ≥ .073). No significant pre–post differences were observed in the down group (all *ps* ≥ .074; Fig. 4B–C). In other words, feedback training tended to reverse the effect obtained through the training itself, in the sense that the (successful) upregulation of the AE during the feedback session tended to induce a particularly low AE after the training was completed. We will discuss possible reasons for this below but conclude that on-task AE levels did not survive the completion of the training and did not transfer to off-task levels obtained right after completion.

### Far transfer

To assess longer-term transfer, we compared resting state (i.e., off-task) AEs obtained before the first training session and at the three post-training assessments following completion of the final training session. The corresponding 2 (Group) × 4 (Timepoint) ANOVA did not reveal any significant main effects (Group: *F*(1, 38) = 0.92, *p* = .343, *η*^2^*_p_* =.024; Timepoint: *F*(2.36, 89.66) = 2.70, *p* = .064, *η*^2^*_p_* = .066) or interaction (*F*(2.36, 89.66) = 0.43, *p* = .685, *η*^2^*_p_* = .011). Thus, there was no evidence for any far transfer to more widely spaced off-task resting-state measures.

### Transfer to task-preparatory states

Next, we analyzed the impact of training on on-task baseline measures obtained in the two behavioral tasks (carried out after the off-task resting state was assessed), right before the respective stimulus was presented (i.e., before the task condition could be known). For the flanker task, the corresponding 2 (Group) × 4 (Timepoint) ANOVA yielded no main effect of Group (*p* = .292) or interaction (*p* = .925), but a significant main effect of Timepoint (*F*(3, 114) = 3.97, *p* = .010, *η*^2^*_p_* = .095) (Fig. 5A). AEs were significantly higher at Post1 (*M* = 0.861, *SE* = 0.043, 95% CI [0.774, 0.949], *p* = .020), Post2 (*M* = 0.866, *SE* = 0.043, 95% CI [0.778, 0.954], *p* = .013), and Post3 (*M* = 0.866, *SE* = 0.046, 95% CI [0.772, 0.960], *p* = .009) than at Pre (*M* = 0.773, *SE* = 0.046, 95% CI [0.680, 0.867]), while no other comparison was significant (all *ps* ≥ .864). In the Go/NoGo task, there was likewise no main effect of Group (*p* = .686) or interaction (*p* = .253), but a significant main effect of Timepoint (*F*(3, 114) = 3.46, *p* = .019, *η*^2^*_p_* = .084) (Fig. 5B). AEs were significantly higher at Post1 (*M* = 0.958, *SE* = 0.041, 95% CI [0.874, 1.041], *p* = .011), Post2 (*M* = 0.951, *SE* = 0.038, 95% CI [0.874, 1.028], *p* = .024), and Post3 (*M* = 0.944, *SE* = 0.049, 95% CI [0.846, 1.043], *p* = .034) than at Pre (*M* = 0.856, *SE* = 0.046, 95% CI [0.762, 0.950]), while no other comparisons were significant (all *ps* ≥ .719). Hence, there was some indication of a training-induced, but instruction-unspecific transfer to the preparatory intervals of both tasks. Even in the absence of resting-state effects, AE during task preparation increased reliably and remained elevated for at least one month.

**Fig. 5.**
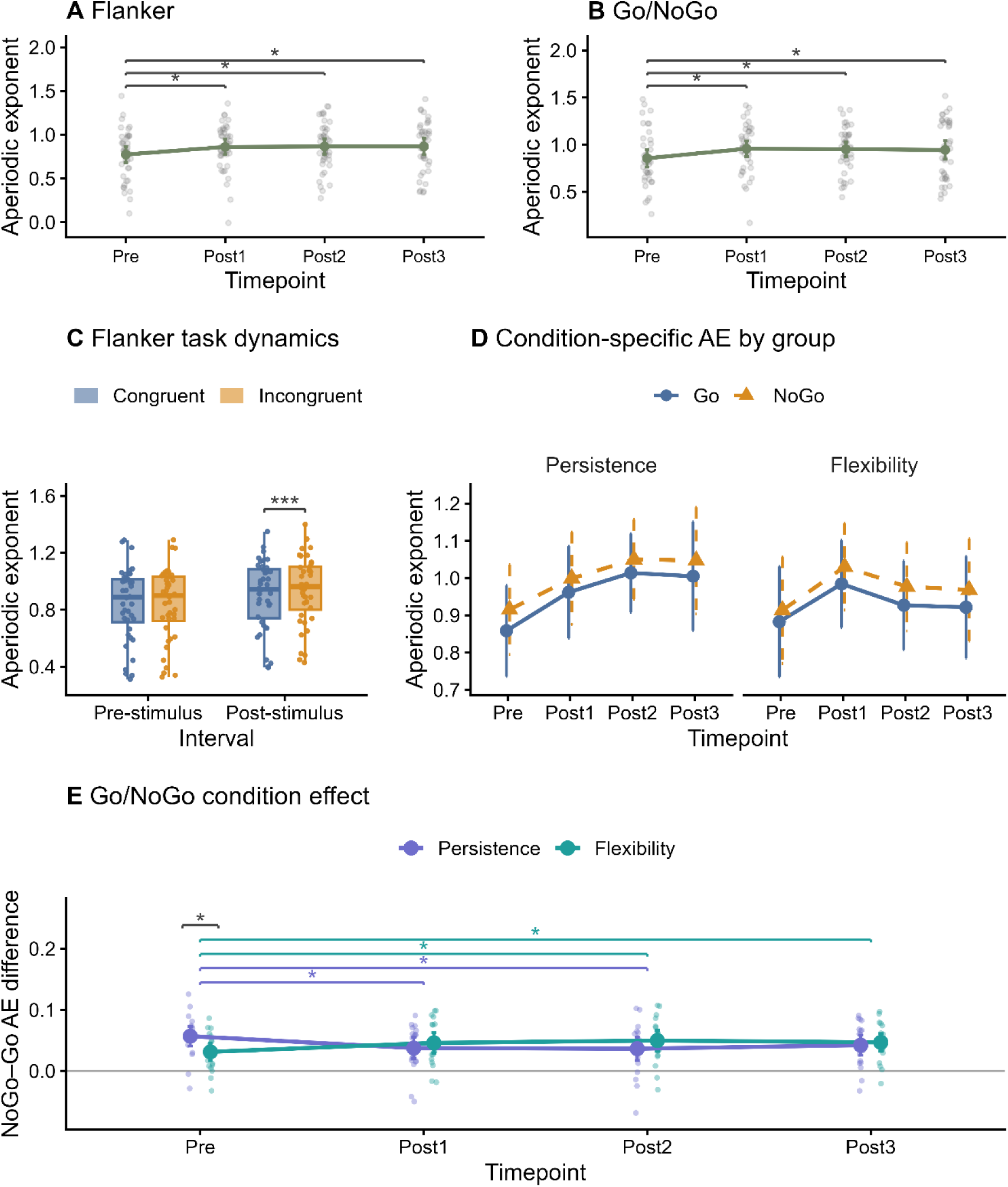
Training-related changes in task-preparatory and task-dependent aperiodic activity. Preparatory aperiodic exponents are shown across timepoints for the **(A)** Flanker and **(B)** Go/NoGo tasks, averaged across groups. Gray brackets indicate comparisons between Pre and the respective post-training assessments. **(C)** Flanker aperiodic exponents are shown as a function of condition and interval, averaged across groups and timepoints. Boxplots show the distributions, and dots represent individual participant values; the gray bracket indicates the condition difference in the post-stimulus interval. **(D)** Go and NoGo aperiodic exponents are shown across timepoints separately for the Persistence and Flexibility groups, averaged across pre- and post-stimulus intervals. **(E)** The corresponding NoGo–Go differences are shown across timepoints for both groups. Colored brackets indicate within-group comparisons between Pre and the respective post-training assessments, whereas the short gray bracket indicates the between-group difference at Pre. Lines and large symbols represent means, and error bars represent 95% confidence intervals. Post-stimulus estimates were based on ERP-removed data. \**p* < .05, ** *p* < .01, \*\*\**p* < .001.

### Does AE control training impact metacontrol?

#### Aperiodic exponent

We assessed the possible training-induced changes in the on-task dynamics of the AE by means of 2 (Group) × 4 (Timepoint) × 2 (Condition: congruent vs. incongruent in the flanker task; go vs. nogo in the Go/NoGo task) × 2 (Interval: pre-stimulus vs. post-stimulus) ANOVAs. In the flanker task, significant main effects of Timepoint (*F*(3, 114) = 4.48, *p* = .005, *η*^2^*_p_* = .105), Condition (*F*(1, 38) = 39.33, *p* < .001, *η*^2^*_p_* = .509), and Interval (*F*(1, 38) = 107.38, *p* < .001, *η*^2^*_p_* = .739) were obtained. Group was not involved in any effect (all *ps* ≥ .149, all *η*^2^*_p_* ≤ .054). The Timepoint effect reflected significantly higher AEs at Post1 (*M* = 0.903, *SE* = 0.042, 95% CI [0.817, 0.988], *p* = .015), Post2 (*M* = 0.908, *SE* = 0.042, 95% CI [0.823, 0.994], *p* = .007), and Post3 (*M* = 0.907, *SE* = 0.044, 95% CI [0.817, 0.997], *p* = .006) than at Pre (*M* = 0.809, *SE* = 0.045, 95% CI [0.718, 0.900]), while no other differences between timepoints were significant (all *ps* ≥ .821). The main effects of Condition and Interval were further qualified by a significant Condition × Interval interaction (*F*(1, 38) = 66.12, *p* < .001, *η*^2^*_p_* = .635), which reflected a significant effect of Condition in the post-stimulus interval (*F*(1, 38) = 75.28, *p* < .001, *η*^2^*_p_* = .665), but not in the pre-stimulus interval (*F*(1, 38) = 0.33, *p* = .572, *η*^2^*_p_* = .008). In the post-stimulus interval, AE was higher in the incongruent condition (*M* = 0.937, *SE* = 0.037, 95% CI [0.862, 1.013]) than in the congruent condition (*M* = 0.906, *SE* = 0.038, 95% CI [0.829, 0.983]; Fig. 5C).

In the Go/NoGo task, significant main effects of Timepoint (*F*(3, 114) = 3.65, *p* = .015, *η*^2^*_p_* = .088), Condition (*F*(1, 38) = 118.22, *p* < .001, *η*^2^*_p_* = .757), and Interval (*F*(1, 38) = 177.26, *p* < .001, *η*^2^*_p_* = .823) were obtained. The Timepoint effect reflected higher AEs at Post1 (*M* = 0.994, *SE* = 0.041, 95% CI [0.912, 1.076], *p* = .012), Post2 (*M* = 0.992, *SE* = 0.038, 95% CI [0.915, 1.069], *p* = .020), and Post3 (*M* = 0.986, *SE* = 0.048, 95% CI [0.889, 1.082], *p* = .025) than at Pre (*M* = 0.893, *SE* = 0.045, 95% CI [0.801, 0.984]), while no other differences between timepoints were significant (all *ps* ≥ .817). The main effects of Condition and Interval were further qualified by a significant Condition × Interval interaction (*F*(1, 38) = 152.65, *p* < .001, *η*^2^*_p_* = .801). While AEs were almost identical for go trials (*M* = 0.926, *SE* = 0.038, 95% CI [0.850, 1.003]) and nogo trials (*M* = 0.928, *SE* = 0.038, 95% CI [0.852, 1.005]) in the pre-stimulus interval, the difference was more pronounced in the post-stimulus interval, with higher AEs for nogo trials (*M* = 1.047, *SE* = 0.036, 95% CI [0.974, 1.121]) than for go trials (*M* = 0.963, *SE* = 0.036, 95% CI [0.890, 1.036]).

The significant Timepoint × Condition × Group interaction (*F*(3, 114) = 3.81, *p* = .012, *η*^2^*_p_* = .091) is illustrated in Fig. 5D. To characterize this interaction, NoGo–Go difference scores were calculated by subtracting AE in the Go condition from AE in the NoGo condition and averaging across the pre- and post-stimulus intervals (Fig. 5E). The corresponding 2 (Group) × 4 (Timepoint) ANOVA yielded the equivalent Timepoint × Group interaction (*F*(3, 114) = 3.81, *p* = .012, *η*^2^*_p_* = .091). Follow-up comparisons indicated that the nogo–go difference decreased from Pre to Post1 (*p* = .029) and Post2 (*p* = .031) in the Persistence group, but increased from Pre to Post2 (*p* = .049) and Post3 (*p* = .044) in the Flexibility group. The groups differed at Pre (*F*(1, 38) = 6.26, *p* = .017, *η*^2^*_p_* = .142), but not at Post1, Post2, or Post3 (all *ps* ≥ .284). To control for this pre-training difference, we conducted a supplementary analysis of the three post-training assessments with the corresponding Pre value as a covariate. This analysis yielded a significant effect of Group (*F*(1, 37) = 7.20, *p* = .011, *η*^2^*_p_* = .163), with a larger adjusted nogo–go difference in the Flexibility group (*M* = 0.053, *SE* = 0.005, 95% CI [0.043, 0.064]) than in the Persistence group (*M* = 0.033, *SE* = 0.005, 95% CI [0.022, 0.043]). Neither the main effect of Timepoint across the three post-training assessments (*F*(2, 74) = 0.02, *p* = .983, *η*^2^*_p_* < .001) nor the Timepoint × Group interaction (*F*(2, 74) = 0.12, *p* = .886, *η*^2^*_p_*= .003) were significant. No other interaction in the original four-factor ANOVA was significant (all *ps* ≥ .058).

To summarize, our findings show the typical increase of AE after the stimulus is presented and, also in agreement with previous findings, more strongly in more persistence-heavy conditions (Zhang et al., 2023). Outcomes suggest that the feedback training taught participants to adjust/increase their AE more strongly to task demands and this change of strategy was still visible one month after the training and in both tasks. There was some evidence that the two instructions induced different strategies.

### Behavior

To assess the possible behavioral consequences of training, we analyzed PEs using separate 2 (Group) × 4 (Timepoint) × 2 (Condition) ANOVAs for the flanker and Go/NoGo tasks. RTs were analyzed using a 2 (Group) × 4 (Timepoint) × 2 (Condition) ANOVA for the flanker task and a 2 (Group) × 4 (Timepoint) ANOVA for the Go/NoGo task, because RTs were available only for go trials in the latter.

#### Pes

In the flanker task, PEs were significantly higher in the incongruent than in the congruent condition (*F*(1, 38) = 126.51, *p* < .001, *η*^2^*_p_* = .769). The main effect of Group (*F*(1, 38) = 7.83, *p* = .008, *η*^2^*_p_* = .171), the Group × Timepoint interaction (*F*(3, 114) = 4.56, *p* = .005, *η*^2^*_p_* = .107), and the Group × Condition interaction (*F*(1, 38) = 5.72, *p* = .022, *η*^2^*_p_* = .131) were also significant. These effects were further qualified by a Group × Timepoint × Condition interaction (*F*(3, 114) = 3.55, *p* = .017, *η*^2^*_p_* = .085). Neither the main effect of Timepoint nor the Timepoint × Condition interaction was significant (both *ps* ≥ .056). To decompose the three-way interaction, we conducted separate 4 (Timepoint) × 2 (Condition) ANOVAs for each group. In the up-group, the main effect of Condition was again significant (*F*(1, 19) = 49.56, *p* < .001, *η*^2^*_p_* = .723), as was the interaction with Timepoint (*F*(2.07, 39.41) = 3.97, *p* = .026, *η*^2^*_p_* = .173). The latter indicated that the congruency effect got smaller from the first to the last assessment, with PEs in the incongruent condition being significantly lower at Post3 than at Pre (*p* = .030), while no corresponding difference was observed in the congruent condition (all *ps* ≥ .126; Fig. 6A). In the down-group, the main effects of Condition (*F*(1, 19) = 76.96, *p* < .001, *η*^2^*_p_* = .802) and of Timepoint (*F*(3, 57) = 4.01, *p* = .012, *η*^2^*_p_* = .174) were significant, while the interaction was not (*F*(3, 57) = 1.86, *p* = .146, *η*^2^*_p_* = .089). The Timepoint effect reflected an increase in PEs at Post2 relative to Pre (*p* = .020) and Post1 (*p* = .026), followed by a decrease at Post3 (*p* = .024) back to a level that did not differ significantly from Pre (Fig. 6B). Hence, the predicted decrease of the condition effect was obtained with up-instruction, while the down-instruction showed only an effect on the general error rate, but not on the condition effect.

**Fig. 6.**
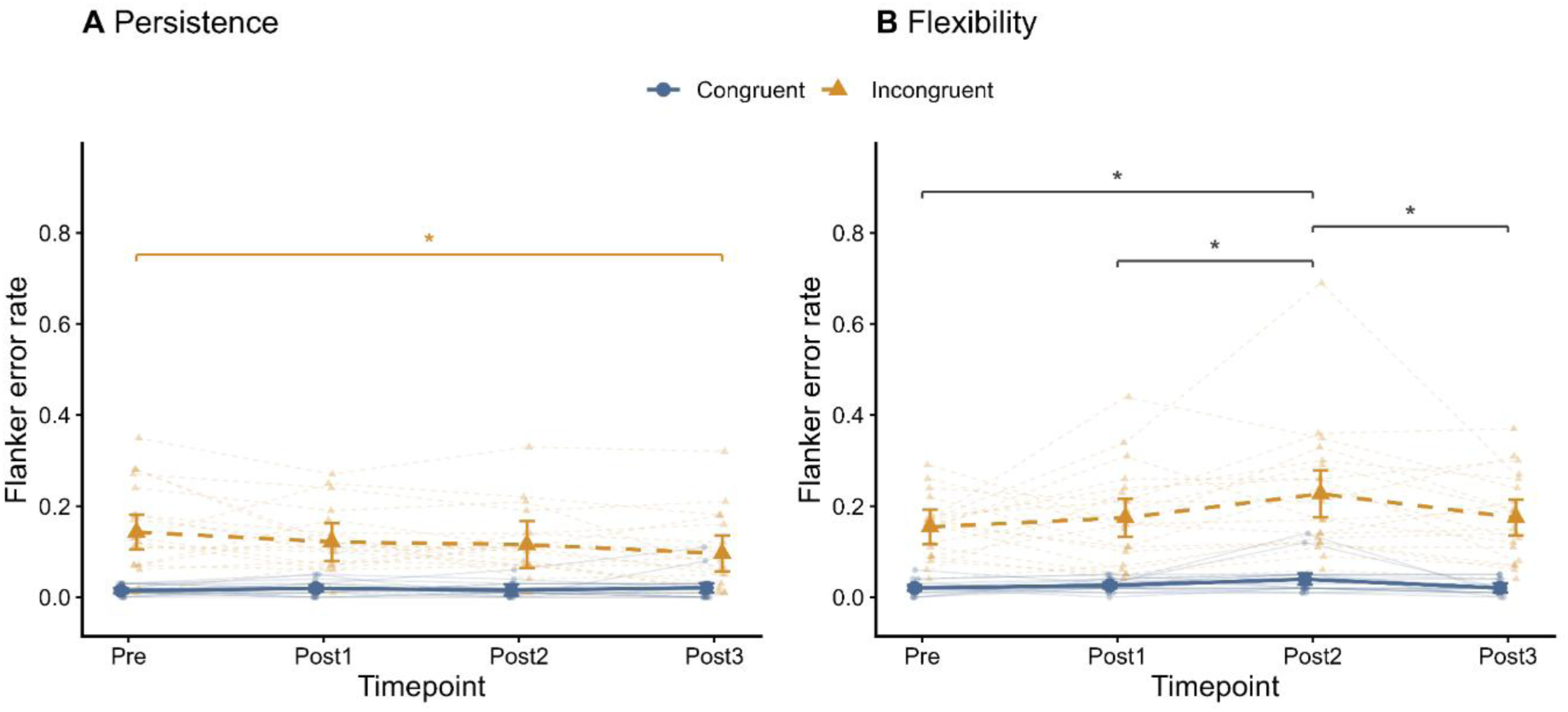
Training-related changes in flanker error rates by group and congruency condition. Error rates are shown across assessments and congruency conditions for the Persistence (**A**) and Flexibility (**B**) groups. Thin lines show individual participant trajectories; bold lines and symbols show estimated marginal means and 95% confidence intervals. Blue circles/solid lines denote congruent trials; orange triangles/dashed lines denote incongruent trials. The orange bracket in **A** indicates the incongruent Pre–Post3 comparison; gray brackets in **B** indicate condition-averaged Timepoint comparisons. * *p* < .05.

In the Go/NoGo task, the only significant outcome was the main effect of Condition (*F*(1, 38) = 49.43, *p* < .001, *η*^2^*_p_* = .565), reflecting higher PEs in nogo than in go trials. In other words, false alarms were more likely than omission errors. No other main effect or interaction was significant (all *ps* ≥ .088).

#### RTs

In the flanker task, the ANOVA yielded significant main effects of Condition (*F*(1, 38) = 356.77, *p* < .001, *η*^2^*_p_* = .904), reflecting longer RTs in the incongruent than in the congruent condition, and Timepoint (*F*(2.29, 86.97) = 4.71, *p* = .009, *η*^2^*_p_* = .110), showing that RTs were significantly shorter at Post1 (*M* = 325.20, *SE* = 2.77, 95% CI [319.60, 330.80], *p* = .029) and Post2 (*M* = 319.43, *SE* = 2.81, 95% CI [313.74, 325.11], *p* = .002) than at Pre (*M* = 331.18, *SE* = 2.73, 95% CI [325.64, 336.71]), and shorter at Post2 than at Post1 (*p* = .006), while no other comparisons were significant (all *ps* ≥ .069). Neither the main effect of Group nor any interaction was significant (all *ps* ≥ .054).

In the Go/NoGo task, only the main effect of Timepoint was significant (*F*(3, 114) = 4.72, *p* = .004, *η*^2^*_p_* = .111), showing that RTs were significantly shorter at Post2 (*M* = 304.45, *SE* = 4.10, 95% CI [296.14, 312.76]) than at Pre (*M* = 316.78, *SE* = 4.93, 95% CI [306.80, 326.75], *p* < .001), Post1 (*M* = 313.18, *SE* = 5.70, 95% CI [301.64, 324.71], *p* = .027), and

Post3 (*M* = 313.20, *SE* = 4.77, 95% CI [303.54, 322.86], *p* = .005), while no other comparisons were significant (all *ps* ≥ .250). Neither the main effect of Group nor the interaction was significant (*ps* > .26). Thus, RTs decreased in both tasks independently of the training group.

This reduction was observed at both the immediate and short-term assessments in the flanker task, but only at the short-term assessment in the Go/NoGo task.

## DISCUSSION

The present study investigated whether aperiodic cortical dynamics are causally related to metacontrol. While previous work has demonstrated robust associations between the AE and individual differences in persistence-flexibility trade-offs (Fan et al., 2026; Pi et al., 2024; Zhang et al., 2023, 2026), the available evidence has remained largely correlational. By using neurofeedback to experimentally manipulate AE, the present study provides a more direct test of causal involvement. Three main findings emerged. First, participants successfully learned to (up-)regulate AE during neurofeedback training. Second, the effects of training generalized beyond the immediate feedback context, particularly during task preparation and performance. Third, neurofeedback-induced changes in AE were accompanied by corresponding alterations in neural and behavioral markers of metacontrol. Together, these findings support the conclusion that aperiodic cortical dynamics are not merely correlated with metacontrol but are causally implicated in the regulation of cognitive state.

### Voluntary Control of Aperiodic Cortical Dynamics

The first important observation is that participants were able to alter AE in instructed directions through neurofeedback. This finding demonstrates that aperiodic activity, often treated as a relatively stable property of neural population dynamics, is amenable to voluntary control. The result extends previous evidence linking AE to cognitive and behavioral variability by showing that this neural dimension can be experimentally manipulated rather than merely observed (Dakwar-Kawar et al., 2023, 2026; Gao et al., 2024, 2025). It also supports the general idea that aperiodic activity is linked to metacontrol—a function that by definition is under voluntary control (Eppinger et al., 2021; Hommel & Colzato, 2017). Notably, evidence for successful upregulation was stronger than evidence for downregulation. This asymmetry may suggest that different regions of the metacontrol space differ in accessibility or stability. More generally, the finding reminds us that the ability to influence a neural variable does not necessarily imply symmetrical control across its entire range. Future work will be needed to determine whether methodological refinements can improve downward regulation or whether the asymmetry reflects more fundamental properties of cortical state regulation.

### Transfer Beyond the Neurofeedback Context

A second noteworthy finding concerns transfer. Neurofeedback effects were not reliably expressed as enduring changes in resting-state AE. At first glance, this might seem inconsistent with successful learning. However, such an interpretation would be difficult to reconcile with the observed changes during task preparation and task performance, several of which remained detectable at follow-up. The pattern suggests that participants did not simply acquire a chronically altered neural state. Instead, they appear to have learned how to deploy particular processing modes when entering cognitively demanding situations. From the perspective of metacontrol theory, this possibility is especially intriguing. Metacontrol is inherently concerned with the adaptive regulation of processing rather than the maintenance of fixed cognitive states (Mekern et al., 2019). The present findings therefore raise the possibility that neurofeedback primarily trains the capacity to enter specific cortical states when circumstances require them. This interpretation also aligns with broader views of cognitive control as context-sensitive state regulation (Braver, 2012). Rather than permanently shifting neural activity toward persistence or flexibility, training may have altered the efficiency with which participants recruited these processing modes. Finally, the observation that on-task effects were more telling than off-task resting-state effects challenges the tendency in many recent studies to rely on resting-state, rather than on-task measures of aperiodic activity (Pi et al., 2024; Wang et al., 2025). While they can be efficiently measured, their diagnostic value might be limited.

### Aperiodic Activity and Metacontrol

The central goal of the study was to determine whether manipulating AE would influence metacontrol-related processing. The observed changes in task-related neural dynamics and behavioral performance suggest that this was indeed the case. Particularly informative were the instruction-specific effects observed during the Go/NoGo task and the corresponding changes in flanker-task performance. Although not every neural or behavioral measure showed reliable modulation, the overall pattern was consistent with the theoretical predictions motivating the intervention. Participants whose training emphasized increased AE exhibited changes associated with greater persistence, whereas participants trained in the opposite direction showed comparatively greater flexibility.

Importantly, these findings do not necessarily imply that aperiodic activity itself constitutes the neural mechanism of metacontrol. It may represent one component of a larger network-level process, a systems-level constraint on information processing, or a macroscopic signature of underlying neural dynamics (Mekern et al., 2019; Pi et al., 2024; Wang et al., 2025). The present results do not distinguish among these possibilities. What they do demonstrate is that modifying aperiodic cortical dynamics changes downstream metacontrol-related processing. This establishes causal relevance and narrows the range of viable theoretical interpretations. More broadly, the findings contribute to a growing literature suggesting that aperiodic activity reflects functionally meaningful aspects of cortical state organization rather than mere background activity (Brake et al., 2024; Preston et al., 2026). The present results extend this perspective beyond correlational evidence by showing that intervention on aperiodic dynamics can alter cognition.

### Implications for Large-Scale Cortical State Regulation

Beyond metacontrol, the findings bear on a more general question: how large-scale cortical dynamics influence cognition. A major challenge in contemporary cognitive neuroscience is identifying neural variables that characterize global processing states yet remain experimentally tractable. Aperiodic activity is increasingly viewed as a candidate measure of such large-scale dynamics (Brake et al., 2024; Preston et al., 2026). The present results suggest that experimentally modifying this dimension alters how information is processed during subsequent cognitive operations. If this interpretation is correct, AE offers a useful window onto mechanisms that regulate processing modes across tasks and cognitive domains (Hemmerich et al., 2026; Pi et al., 2024; Wang et al., 2025). Rather than reflecting local computations, aperiodic activity may index system-level constraints shaping the operation of multiple cortical networks. This possibility remains necessarily tentative. Establishing the precise relationship between AE and underlying neural mechanisms will require converging evidence from neurophysiology, computational modeling, and causal interventions. Nevertheless, the current findings demonstrate that aperiodic dynamics merit consideration as an active component of cortical state regulation rather than a passive byproduct of neural activity (Brake et al., 2024; Preston et al., 2026).

### Limitations and Future Directions

Several limitations should be acknowledged. First, the asymmetry between upward and downward regulation limits conclusions about the full range of controllability of AE. Second, although the training-induced effects were consistent with metacontrol theory, effect sizes varied across measures, indicating that the link between aperiodic dynamics and behavior is unlikely to be direct or one-to-one. Third, the present study was not designed to identify the neural mechanisms underlying AE itself. Consequently, the results establish causal involvement without resolving what physiological processes the exponent ultimately reflects. Future studies should examine whether stronger or longer training protocols increase bidirectional control, whether similar effects emerge across additional cognitive domains, and how aperiodic dynamics interact with other dimensions of brain activity. Such work will be necessary to determine how alterations in large-scale cortical state translate into specific cognitive outcomes.

## Conclusion

The present study provides experimental, causally relevant evidence that aperiodic cortical dynamics can be voluntarily regulated and that such regulation influences metacontrol-related processing. By moving from observation to intervention, the findings strengthen the case that aperiodic activity is causally involved in the regulation of cognitive state. More generally, they support the emerging view that large-scale cortical dynamics play an active role in shaping human cognition and offer a promising target for investigating the neural foundations of adaptive behavior.

## CREDIT AUTHORSHIP CONTRIBUTION STATEMENT

**Yaru Zhang**: Writing – review & editing, Writing – original draft, Formal analysis, Investigation, Methodology, Software, Visualization, Data curation. **Meng Zhang**: Writing – review & editing, Data curation. **Mengyao Yang:** Writing – review & editing, Data curation. **Lorenza Colzato**: Writing – review & editing, Writing – original draft, Conceptualization. **Bernhard Hommel**: Writing – review and editing, Writing – original draft, Supervision, Funding acquisition; Project administration; Conceptualization.

## ETHICS DECLARATION

Written informed consent to take part in the study and to publish the article has been obtained from all participants or their legal representatives. The privacy rights of participants have been observed.

This study was performed in compliance with relevant laws, regulatory frameworks and guidelines where the research took place. This study was conducted in accordance with Declaration of Helsinki standards. This study was approved by the Ethics Committee of Shandong Normal University (SDNU 2025006).

## DECLARATION OF GENERATIVE AI AND AI-ASSISTED TECHNOLOGIES IN THE WRITING PROCESS

During the preparation of this work the authors used ChatGPT to improve language and readability. After using this tool/service, the authors reviewed and edited the content as needed and take full responsibility for the content of the published article.

## ACKNOWLEDGEMENTS

We thank Jie Cheng, a product engineer, for technical support with the EEG equipment, and all the participants for taking part in the study.

## DATA AVAILABILITY

The aggregated data analyzed in this article are available via the Open Science Framework: https://osf.io/58ncv/overview. All data can be obtained from Yaru Zhang upon reasonable request.

